# Heritable memory genes allow reconstructing cell-division lineages from a single snapshot scRNA-seq dataset

**DOI:** 10.64898/2026.12.05.771560

**Authors:** Suvranil Ghosh, Rachana S Adiga, Archishman Raju, Shaon Chakrabarti

## Abstract

Cell lineage relationships are predictive of cell fate in diverse contexts, including drug tolerance and development. However, existing methods for tracking lineages require genetic engineering or specialized sequence enrichment, limiting their use in clinical settings. Recent work shows that “memory genes” can have expression levels that are heritable over several cell divisions. Leveraging these genes, we show that coarse lineage relationships can be directly inferred from a single-time-point scRNA-seq dataset. We demonstrate that a power law in the eigenspectrum of the cell covariance matrix indicates the presence of lineage information, and that spectral clustering on the corresponding eigenvectors recovers this information. Building on these results, we develop Power-TRACE (Transcriptomic Reconstruction of Ancestry from Covariance Eigenvectors), an algorithm to infer lineage relationships directly from scRNA-seq data. Power-TRACE outperforms methods that use gene-expression-based similarity to cluster cells, and predicts coordinated expression of drug-resistance-associated genes in a patient breast cancer tissue dataset.

## 1 Introduction

Fluctuations in cellular RNA, protein, and methylation levels result in heterogeneous states among isogenic cells, and these states can be transiently inherited across multiple cell divisions.^1–6^ Heritable cell states drive clonally related cellular lineages to respond similarly to various perturbations, ranging from cancer therapies to viral infections.^7–10^ For example, cancer cells that die (or survive) upon chemotherapy administration in culture conditions are related by lineage rather than spatial location in the dish.^2,11^ Consequently, lineage identity appears to be predictive of cellular fate, thereby making it important to identify lineage structure within cellular populations. Interestingly, the question of how causal genealogy is in determining fate has been a long-standing one in developmental biology, and lineages reflecting the genealogy of the cell should be distinguished from developmental lineages that track the ancestry of cell fates.^12–14^

A variety of approaches have been developed to track lineage relationships between cells.^15,16^ Historically, lineages were reconstructed by direct observation of dividing cells,^17,18^ an approach that continues to be used with time-lapse microscopy to measure correlations in cell state or fate between sister and cousin cells.^2,11,19–21^ More recently, prospective methods introduce synthetic DNA barcodes into cells, either as static lentiviral barcodes that label all descendants of a single cell,^5,7,8,22^ or as evolving barcodes that accumulate CRISPR–Cas9-induced edits over successive divisions.^23–26^ Retrospective methods instead rely on naturally occurring marks that are inherited by daughter cells, including somatic mutations in the nuclear genome,^27^ mutations in mitochondrial DNA,^28,29^ and stochastic changes in DNA methylation, termed epimutations.^30–32^ Among them, static lentiviral barcodes used alongside single-cell transcriptomics have emerged as one of the most popular methods to identify clonal relationships and understand the role of non-genetic heterogeneity in determining cell fate.^5,7,8,22^

However, each of these methods comes with its own limitations. Time-lapse microscopy provides complete lineage trees but is restricted to cells cultured *in vitro*, can typically follow only a few generations, and offers limited molecular information about the tracked cells.^2,19–21^ The use of lentiviral barcodes requires genetic engineering and hence is not feasible in clinical settings. Naturally occurring marks avoid this requirement, but somatic nuclear mutations are rare while detection of mitochondrial variants and epimutations relies on specialized enrichment or noisy single-cell methylation profiling.^29,31,32^ Each of these approaches requires either genetic engineering or dedicated measurements that are not typically part of standard transcriptomic methods like 10x. There is therefore increasing interest in inferring lineage information directly from the easily-measured single-cell transcriptome, though few methods exist to perform such direct inference.^16^ The rationale behind using RNA levels to infer lineages derives from the notion of “memory genes”, genes whose expression state is transiently heritable.^4,5,33^ These genes will consequently have higher correlation in expression among closely related cells, potentially allowing identification of lineage structure. One recent example leveraging this idea is GEMLI, which uses hierarchical clustering to identify small to medium-sized lineages directly from transcriptomic data.^34^ Another recent approach uses metric learning on low-dimensional embeddings to reconstruct lineage trees.^35^

Previously, we published Power-Seek, a method to identify memory genes directly from a single-time-point scRNA-seq dataset.^33^ Our method relied on a specific signature of lineage similarity: a power law in the eigenspectrum of the cell covariance matrix. Here, we first test whether the presence of power laws correlates with lineage identity and demonstrate that memory genes are crucial for reconstructing lineages from scRNA-seq data. Subsequently, we show that the eigenvectors of the cell covariance matrix carry information on lineages and can be leveraged to identify coarse clonal relationships directly from the transcriptome. Based on our theoretical results, we develop Power-TRACE (**T**ranscriptomic **R**econstruction of **A**ncestry from **C**ovariance **E**igenvectors), an algorithm that utilizes the eigenvectors via spectral clustering to identify clonal relationships. Power-TRACE outperforms methods that discover clusters directly in gene-expression space across a variety of datasets with known ground truth lineages. In a patient-derived breast cancer tissue dataset without barcodes, Power-TRACE discovers lineages with coordinated expression patterns of well established drug tolerance markers, thereby extending previous results on cell lines^4,5,36^ to the clinical setting. Unlike other methods where the validity of predicted lineages is hard to judge in the absence of ground truth information, Power-TRACE also provides two checks that allow assessing the clustering results. Overall, our work provides a novel approach to reconstructing lineages from standard scRNA-seq datasets, without requiring engineered barcodes or sequence enrichment strategies.

## 2 Results

### 2.1 Datasets exhibiting power laws carry lineage information

We first test for the presence of power laws in a variety of barcoded scRNA-seq datasets including one melanoma cell line^37^ and two breast cancer cell lines^8,38^ (Figure 1). All three datasets exhibit a power law in the eigenspectrum of the cell covariance matrix (Fig. 1A-C) although the exponent of the power law varies widely across the three datasets, ranging from 0.67 to 0.34 (see **Methods** and **SI Section 1**). A higher power-law exponent should theoretically correspond to more lineage-related memory as we had shown in our previous work.^33^ Next, we apply our previously published algorithm, Power-Seek,^33^ to identify memory genes in each of these datasets. Briefly, Power-Seek ranks every gene using only the transcriptome, with a higher rank indicating longer memory. For our subsequent analysis, top-ranked genes (Power-Seek rank near 1) are treated as memory genes and bottom-ranked genes as non-memory genes. If memory genes carry lineage information, a cluster of cells with similar expression of memory genes should share fewer unique barcodes than a randomly sampled cluster of the same size. To test this, we consider a cluster of cells by selecting the top-*n* cells with high expression in a given memory gene and count the number of unique lineages in this cluster (**Methods**). Fig. 1D shows this number for the melanoma cell line, averaged across memory genes. The corresponding cluster defined for non-memory genes contains more unique lineages. Given the empirical lineage size distribution (**SI Section 2**), we also calculate the number of unique lineages expected for randomly sampled cells (**Methods**). As expected, this random baseline overlaps with the curve for non-memory genes. We see a similar, though weaker, trend for the first breast cancer cell line in Fig. 1E. However, the curves for memory and non-memory genes are within one standard deviation of each other for the second breast cancer cell line (Fig. 1F). We conclude that the memory genes identified by Power-Seek carry lineage information. However, this information is contingent on the given dataset having a sufficiently large power-law exponent.

**Figure 1:**
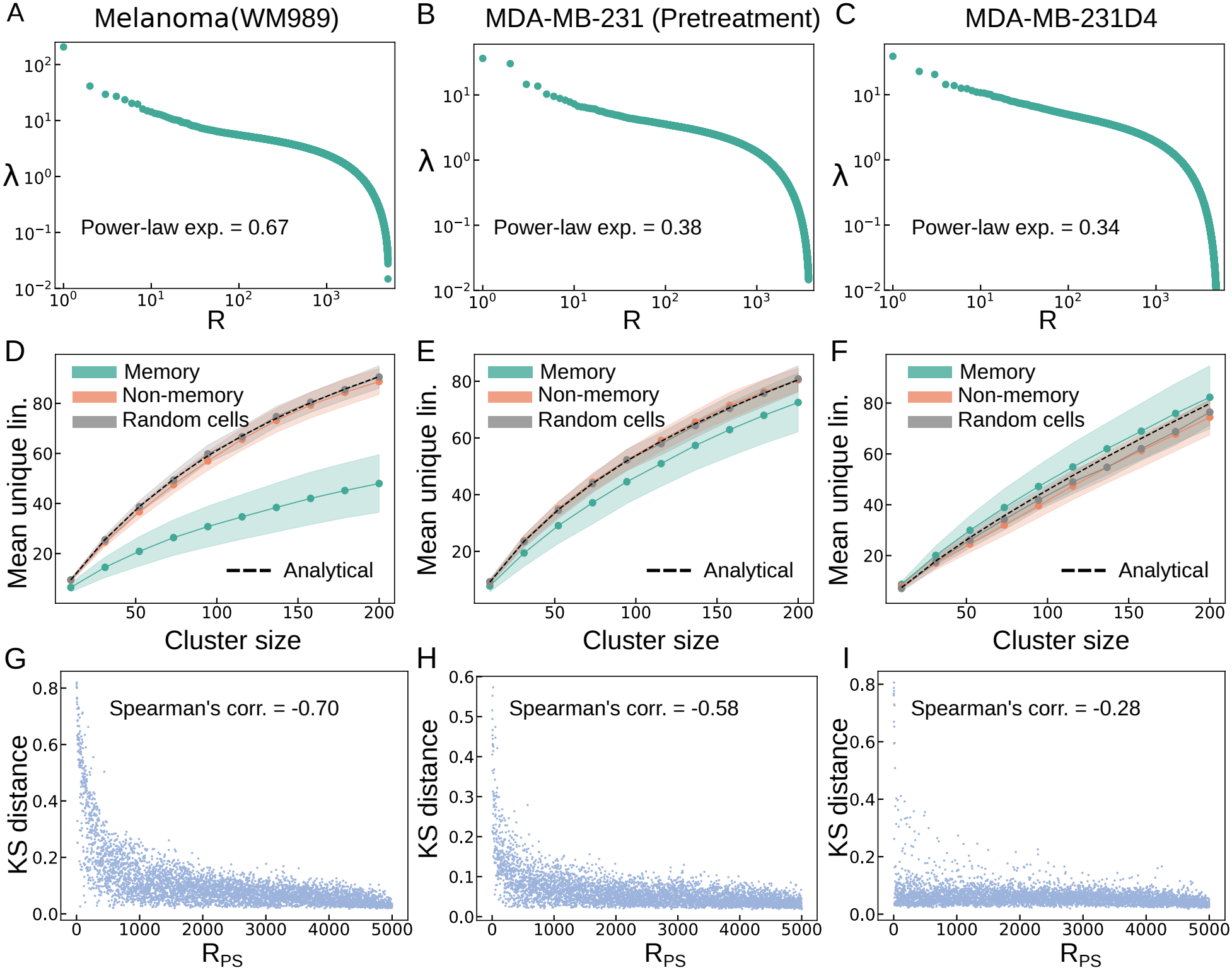
The power-law exponent tracks lineage information in barcoded datasets. (A-C) The eigenspectrum of the cell covariance matrix plotted as a function of rank for (A) a melanoma (WM989) and (B-C) two different breast cancer cell line datasets. (D-F) The mean number of unique lineages in a cluster formed by taking the top-*n* cells highly expressing a memory gene (green) or a non-memory gene (orange), plotted for each of the datasets. The expected number for randomly sampled cells is shown in grey for comparison. The black dashed line shows the analytical result for this number (**Methods**). The shaded area shows one standard deviation. (G-I) The average KS distance between the expression distribution of each gene in the top-*n* (here, *n* = 50) cluster defined by a memory gene and its distribution across all cells; plotted as a function of the Power-Seek rank, for each of the datasets.

To test this further, we define a cluster by selecting *n* cells with the highest expression of a given memory gene. For each gene, we then measure the Kolmogorov–Smirnov distance (KS distance) between the distribution of gene expression in this cluster and the distribution of gene expression across all cells. We average this KS distance over clusters defined by the first 10 ranked memory genes. If the cluster consists of cells that are lineage-related, we expect top-ranked genes to have larger KS distances. This is true for the melanoma dataset (Fig. 1G), but the relationship is weaker for the MDA-MB-231 (Pretreatment) breast cancer dataset and weakest for the MDA-MB-231D4 dataset, (Fig. 1H, I) consistent with our result above. We perform a similar test using the ground truth lineage information, and observe a qualitatively similar result (see **SI Section 3**).

### 2.2 Spectral clustering recovers lineage relationships

Having established that datasets with sufficiently large power-law exponents carry lineage information, we next asked whether this information can be directly recovered from the transcriptome in a principled manner. In our previous work, we calculated the true or ensemble-averaged cell covariance matrix for a simple model of gene regulation, in which each gene’s expression relaxes to a steady state with a characteristic timescale^33^ (**Methods**). Memory genes in this framework are defined by relaxation timescales that are slow compared to the cell-cycle time. In the presence of memory genes, the structure of the true cell covariance matrix in this model reflects lineage relationships: sister, cousin cells etc. are more correlated with each other than random cells are (Fig. 2A). The eigenvalues of the true cell covariance matrix are widely spaced and degenerate. The corresponding eigenvectors reflect the lineage structure (see **SI Section 4**). The eigenvectors of an example lineage with eight cells are shown in Fig. 2B. The first non-trivial eigenvector has positive loadings on one branch and negative loadings on the other, and separates the coarse lineage structure. The second and third eigenvectors have equal loadings on sisters but opposite loadings on first cousins. The remaining four eigenvectors have opposite loadings on sisters. Thus, the top eigenvectors carry information about the coarse lineage structure, while those with small eigenvalues have information about finer lineage relationships. We also note here that whenever the eigenvalues have a degeneracy, any rotation of the corresponding eigenvectors within their subspace yields an equally valid eigenbasis.

**Figure 2:**
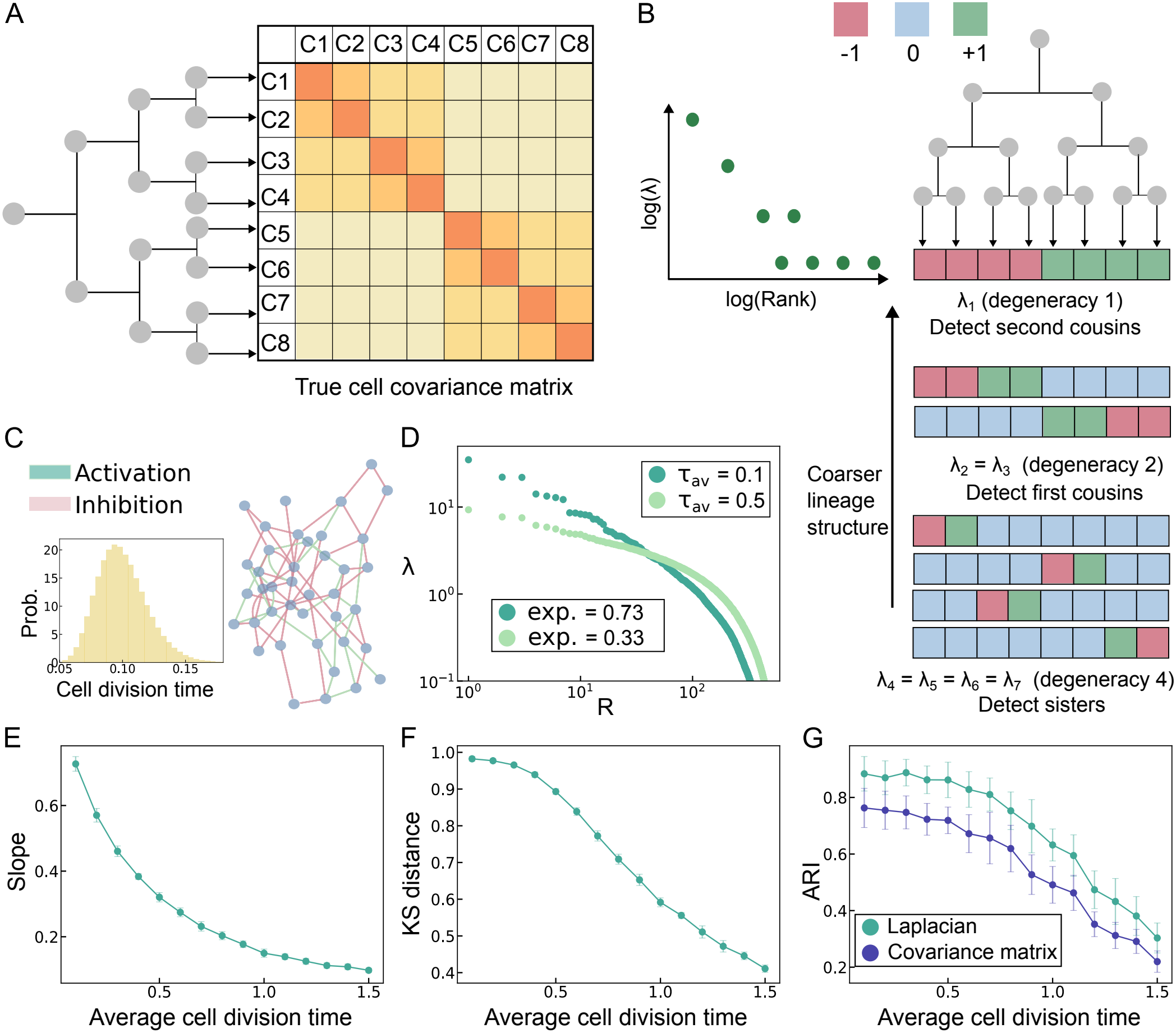
Spectral clustering recovers lineage information. (A) An example lineage with eight cells and the corresponding true cell covariance matrix; more closely related cells are more strongly correlated (darker colour). (B) The eigenvalues of the true covariance matrix plotted as a function of rank show wide spacing and degeneracy. The corresponding eigenvectors encode lineage information, except the first eigenvector which is not shown. (C) A schematic of the gene regulatory network used in our simulations, along with an example distribution of the cell division times. (D) The eigenvalue spectrum has a power law whose exponent decreases with increasing average cell division time. Here, number of cells *n*_*c*_ = 512, number of genes *n*_*g*_ = 1024, number of replicates = 20. If it is not otherwise stated, we use the same parameters for all simulations. (E) The power-law exponent decreases as a function of average cell division time. (F) Cells whose common ancestor is more than 4 divisions away are considered to belong to different lineages. The KS distance between the distribution of pairwise cell-cell correlations in predicted clusters and in randomly chosen cell pairs decreases with increasing average cell division time. (G) The Adjusted Rand Index (ARI) between clusters identified by spectral clustering and ground truth, using either the graph Laplacian or the sample covariance matrix, shown as a function of average cell division time.

This naturally motivates the use of spectral clustering, a well-established set of algorithms which cluster data points using the eigenvectors of a matrix that captures pairwise similarities. This matrix is set up by first constructing a distance matrix between the data points. In our context, the standardized covariance between two cells can be naturally used to define a distance between them (**Methods**). This distance matrix is then used to construct an affinity matrix and subsequently a graph Laplacian matrix (**Methods**). As we show in the SI, the true graph Laplacian matrix and the true cell covariance matrix share exactly the same eigenvectors (see **SI Section 5**).

In practice, however, an scRNA-seq dataset provides a single snapshot, so lineage relationships must be inferred from a single sample rather than from the ensemble-averaged true covariance. To test whether we can better recover lineage relationships from the sample covariance eigenvectors or the sample graph Laplacian eigenvectors, we simulated a gene regulatory network model in a population of dividing cells (**Methods**). To ensure that our results are not specific to uniform symmetric trees, we model heterogeneity in cell division times (Fig. 2C; **Methods**). First, we verify that the eigenvalues of the cell covariance matrix follow a power law in our model. Increasing the average cell-division time (keeping the characteristic relaxation timescales of different genes fixed) reduces the power-law exponent (Fig. 2D). In our model, the power-law exponent and the KS distance between the distribution of pairwise cell-cell correlations in predicted clusters and in randomly chosen cells both reduce with increasing average cell division time (Fig. 2E-F). Therefore, a larger power-law exponent indicates the presence of lineage relationships, consistent with our empirical results. Finally, we perform spectral clustering using either the sample graph Laplacian matrix or the sample covariance matrix (**Methods**). We measure the effectiveness of clustering by using the adjusted Rand index (ARI) between the clusters obtained by spectral clustering and the true clusters defined by the lineage relationships. An ARI value of 1 indicates perfect clustering, while 0 is the expected value for randomly chosen clusters. We find that the ARI decreases as a function of cell division time (Fig. 2G). Furthermore, the sample graph Laplacian better recovers lineage relationships than the sample covariance matrix, as demonstrated by the consistently higher ARI (Fig. 2G), motivating its use in our subsequent analysis.

### 2.3 Power-TRACE: an algorithm to find lineage relationships from single-sample scRNA-seq data

Building on our results above, we next develop Power-TRACE, an algorithm to find lineage relationships from a single-snapshot scRNA-seq dataset. As we demonstrated, memory genes carry information on lineage relationships. This information is reliable only when the eigenspectrum of the cell covariance shows a sufficiently large power-law exponent. Our algorithm therefore first checks whether this condition is met. If it is, we apply Power-Seek^33^ to obtain a ranked list of memory genes. The top 2500 memory genes are used to construct a reduced data matrix, which only retains memory gene expression. As we explain below, this step is optional and the full data matrix can be used for subsequent steps. We construct updated cell covariance and graph Laplacian matrices. We then apply a spectral clustering algorithm to find lineage-related clusters using the graph Laplacian (Fig. 3A). This end-to-end pipeline constitutes our lineage reconstruction algorithm Power-TRACE (**Methods**).

**Figure 3:**
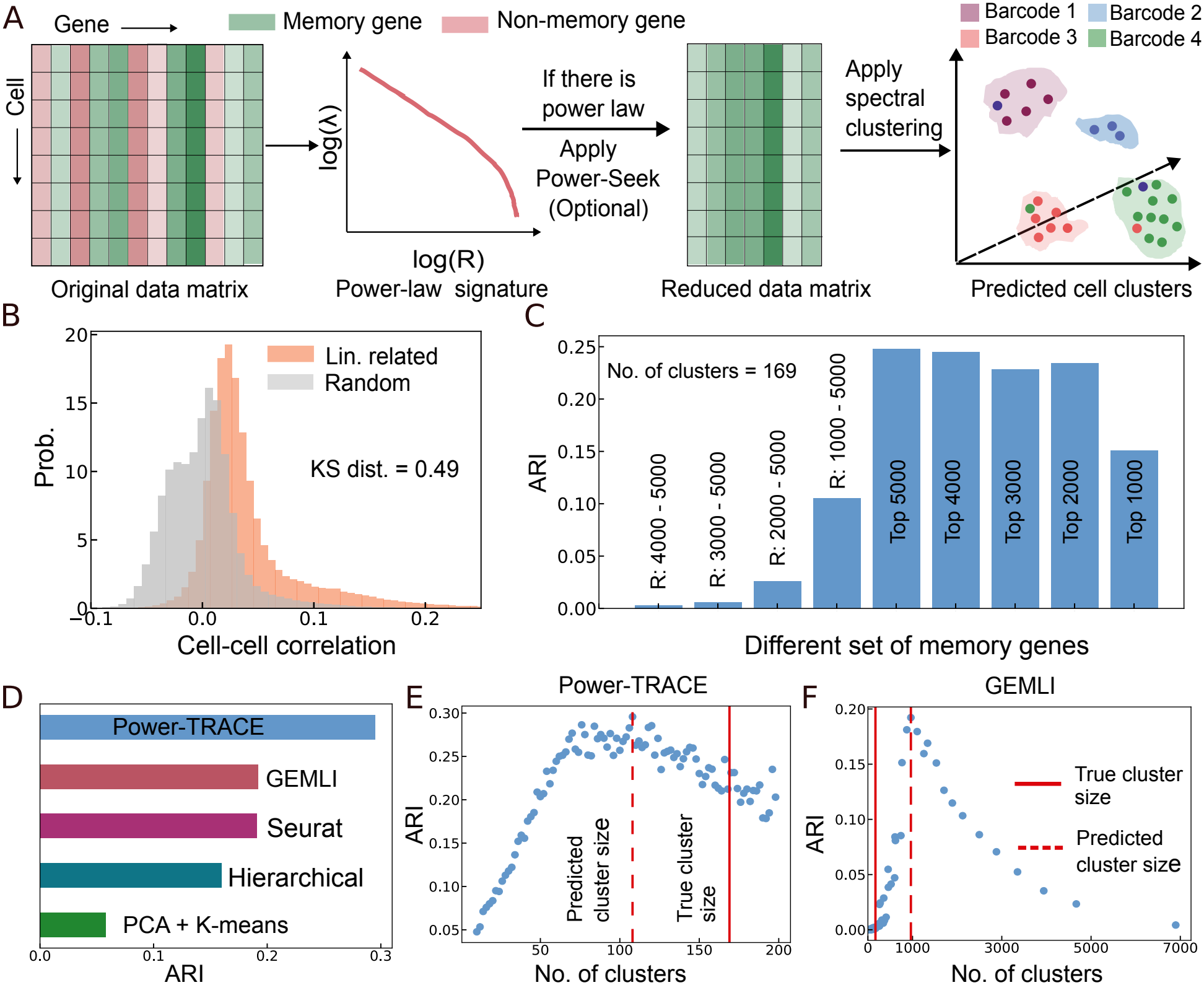
Power-TRACE recovers lineage structure more accurately than GEMLI. (A) Schematic of our algorithm. We first find the eigenspectrum of the cell covariance using the original cell-by-gene matrix. If the spectrum follows a power law with a sufficiently large exponent, we optionally apply Power-Seek to find the top 2500 memory genes. These genes are used to construct a reduced data matrix, from which we calculate an updated cell covariance matrix. This covariance matrix is used to define the distance for spectral clustering (see **Methods**). (B) The distribution of cell-cell correlation for lineage-related cells (sharing a barcode) and randomly sampled cells is sufficiently separated (KS distance = 0.49) for the melanoma dataset. (C) Keeping different sets of genes based on Power-Seek rank shows that clustering based on the top 1000 ranked genes gives a higher ARI than clustering based on all the genes ranked between 1000 and 5000. The bottom 1000 ranked genes carry no lineage information. Increasing the number of genes kept beyond the top 2000 ranked genes has a small effect on the ARI. (D) A method comparison between Power-TRACE, GEMLI and other standard clustering algorithms. (E-F) The ARI between barcode-defined clusters and clusters identified by (E) Power-TRACE and (F) GEMLI, as a function of the number of clusters.

We first perform this analysis for the melanoma dataset, which shows the strongest evidence that gene expression carries lineage information. This is confirmed by comparing the distribution of cell-cell correlations among lineage-related cells (as defined by the barcodes) with that among random cells (Fig. 3B, **SI Section 6**). The KS distance between the two distributions is 0.49. Fig. 3C shows the ARI obtained by using different sets of genes as the input to spectral clustering. The non-memory genes lead to an ARI near zero. Moreover, increasing the number of genes beyond the first 2000 ranked genes seems to have little to no effect on the ARI. This confirms that the memory genes carry lineage information but also suggests that Power-Seek need only be optionally used before clustering. Later, we show certain cases in which restricting the space to the set of memory genes can improve the ARI, but in most of the cases that we consider, including non-memory genes does not worsen the clustering. Nevertheless, the presence of memory genes is crucial to being able to cluster correctly.

We compare the ARI obtained by Power-TRACE against GEMLI as well as various standard clustering methods in Fig. 3D. Power-TRACE outperforms all of these methods in this dataset. The ARI we obtain is 0.3, higher than the ARI obtained by GEMLI, 0.2. In particular, standard clustering methods such as hierarchical clustering or PCA + *k*-means clustering on the gene expression data itself do not do as well as spectral clustering. The distance between cells in the space of eigenvector weights thus better captures lineage relationships than distances in gene expression space, which mainly reflect similarity in cell states. We also show in **SI Section 7** that removing cell cycle genes does not significantly affect the performance of the algorithm. The ARI values obtained are not very high. As we show in **SI Section 8**, even idealized simulations without technical noise, sparsity etc. give ARI values near 0.68 for parameter values matched to the data, suggesting that the theoretical expectation is already low.

The number of clusters is an input to spectral clustering. Later, we discuss how to determine this number directly from scRNA-seq data. Here, we plot the ARI compared to ground truth using lineage barcodes as the number of clusters varies (Fig. 3E). The best ARI occurs at 108 clusters, much closer to the true number of unique barcodes (169). In contrast, GEMLI reaches its best ARI at a far larger number of clusters (Fig. 3F). In general, GEMLI is biased towards finding smaller clusters, whereas our method recovers the coarse lineage structure. Hence, the ARI for GEMLI at the true number of clusters (unique barcodes) is close to zero, whereas it is 0.21 for our method.

### 2.4 Power-TRACE outperforms existing methods when power-law exponents are large

We next test Power-TRACE on an additional four datasets (**Methods**). Comparing the best ARI obtained across numbers of clusters, our method outperforms GEMLI on both replicates of the melanoma dataset (Fig. 4A). It similarly outperforms GEMLI in the first breast cancer dataset both before and after treatment. However, GEMLI performs better than our algorithm in the second breast cancer dataset. We also show the ARI at the true number of clusters, as determined by the number of barcodes. Here, our method performs significantly better on the melanoma dataset, while the results are mixed for the other datasets (Fig. 4B). We note, however, that the ARI values in these other datasets are so low for both methods that they are only slightly better than chance. As noted previously, the power-law exponent in the breast cancer dataset (MDA-MB-231D4) is small. Consistent with this, the distribution of cell-cell correlation among lineage-related cells is difficult to distinguish from that of randomly sampled cells (KS distance = 0.11, Fig. 4C).

**Figure 4:**
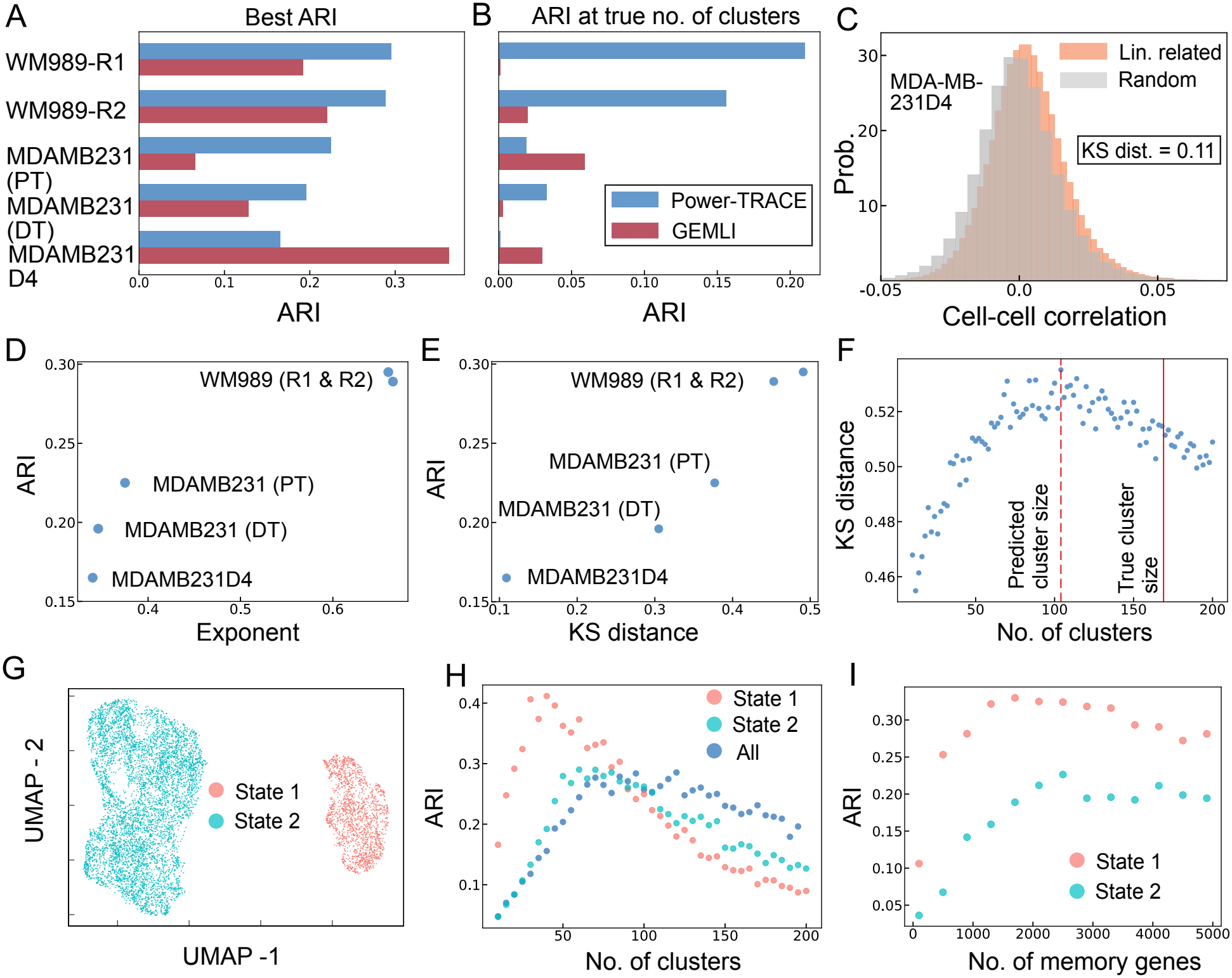
Power-TRACE results improve by separating cell states. (A) The best ARI obtained over all numbers of clusters by Power-TRACE (blue) and GEMLI (red). (B) A plot of the ARI at the true number of clusters for Power-TRACE (blue) and GEMLI (red). (C) The histogram of the cell-cell correlation for lineage-related and randomly chosen cells has little separation (KS distance = 0.11) in the MDA-MB-231D4 breast cancer dataset. (D, E) The ARI for Power-TRACE improves with increasing (D) power-law exponent and (E) KS distance between the distribution of cell-cell correlations in lineage-related and randomly chosen cells. (F) The number of clusters can be predicted by choosing the number that maximizes the KS distance between the distributions of cell-cell correlations in predicted clusters and in randomly chosen cells. (G) UMAP embedding of gene expression shows two clearly separated cell states (State 1, 2) in the melanoma dataset. (H) Separating cell states before applying Power-TRACE improves the ARI. (I) Keeping non-memory genes decreases the ARI after separating these two states. Here, we use the number of clusters from the ground truth (81 for State 1 and 88 for State 2).

Across these datasets, the ARI between our clusters and barcode-defined clusters increases with the power-law exponent, indicating that our algorithm’s performance improves with an increasing power-law exponent (Fig. 4D). Similarly, the ARI we obtain is high only when the correlations between lineage-related cells are sufficiently distinct from those among randomly sampled cells, as measured by the KS distance (Fig. 4E).

So far, we have evaluated the ARI as a function of a varying number of clusters using datasets where ground truth is available. In practice, the number of clusters must be determined directly from the data. We propose to use the KS distance for this purpose. In Fig. 4F, we plot the KS distance between the distribution of cell-cell correlations within algorithm-determined clusters and that within randomly sampled cells. The number of clusters at which this distance peaks (108 in this case) gives us a predicted number of clusters. This number compares well with the true number of clusters (169) in the melanoma dataset.

Often in datasets, gene-expression has clearly separated clusters because of the presence of multiple cellular states. We show how our algorithm can be refined by separating such existing cellular states. A UMAP embedding of the melanoma dataset shows two clearly separated clusters (Fig. 4G). These two clusters share very few barcodes. Applying our algorithm separately to these two states increases the ARI to above 0.4 for State 1, as shown in Fig. 4H. Further, the ARI obtained when applying Power-TRACE to these two clusters independently is greater when only memory genes are kept (Fig. 4I), suggesting that it may be beneficial in some cases to reduce the data matrix. In general, we expect that clearly separated cell states will also have different lineages, and this improvement may be contingent on this property.

### 2.5 Lineages predicted by Power-TRACE in patient breast cancer tissue show coordinated expression states of genes related to drug-tolerance

We next explore whether lineages in a patient tissue sample exhibit coordinated expression of groups of genes associated with drug tolerance. A growing body of work suggests that genes whose expression levels prime cancer cells to tolerate future drug exposure are often memory genes expressed in a coordinated fashion.^4,5,36,37,39^ Indeed, the coordinated expression pattern was shown to be more predictive of post-drug fate than single memory gene expression levels.^5^ However, these studies have been carried out in cell lines, since it is challenging to reconstruct lineages in patient tissue samples where genetic engineering is not possible. Therefore, it remains unknown whether the same phenomenon occurs in cancer tissues.

Towards this end, we analyze scRNA-seq data from a patient breast cancer tissue sample (invasive ductal carcinoma; ER-positive, PR-negative, HER2-positive; TNM stage T2N1M0).^40^ In our previous work, we showed that the eigenspectrum of the cell covariance matrix in this dataset follows a power law,^33^ with an exponent of 0.47; hence, we applied Power-TRACE to the subset of epithelial and epithelial-derived cell types in this dataset^33^ (**SI Section 9**). Several genes associated with drug tolerance in breast cancer, including *FAT1, JAG1, NOTCH4, RUNX2* and *ITGA6*, rank among the top memory genes in this dataset (Fig. 5A).^41–44^ These genes act through distinct mechanisms. In ER-positive, HER2-negative breast cancer, loss of *FAT1* elevates CDK6 expression through the Hippo pathway, allowing cells to continue through the cell cycle despite CDK4/6 inhibitor treatment.^41^ It is also known that JAG1-NOTCH4 signaling increases cancer stem cell activity and drives resistance to endocrine therapy.^42^ These mechanisms were characterized in ER-positive breast cancer treated with CDK4/6 inhibitors or endocrine therapy. Whether *FAT1* loss has a similar effect in HER2-positive tumors such as the one analyzed here is not known, although JAG1-dependent Notch signaling has also been linked to resistance to HER2 inhibition in HER2-positive breast cancer.^45^ Four of the five genes encoding canonical NOTCH ligands (*JAG1, JAG2, DLL1* and *DLL4*) appear among our top-ranked memory genes; the fifth, DLL3, acts mainly as an inhibitor of Notch signaling. Of these, JAG1 and DLL1 have established roles in breast cancer drug resistance.^42,46^ We previously reported that genes related to the extracellular matrix and to the cell-matrix remodeling, such as *SPARC, SPARCL1, ITGA6* and *FN1*,^47^ which are all top-ranked memory genes, form the most overrepresented functional category.^33^

**Figure 5:**
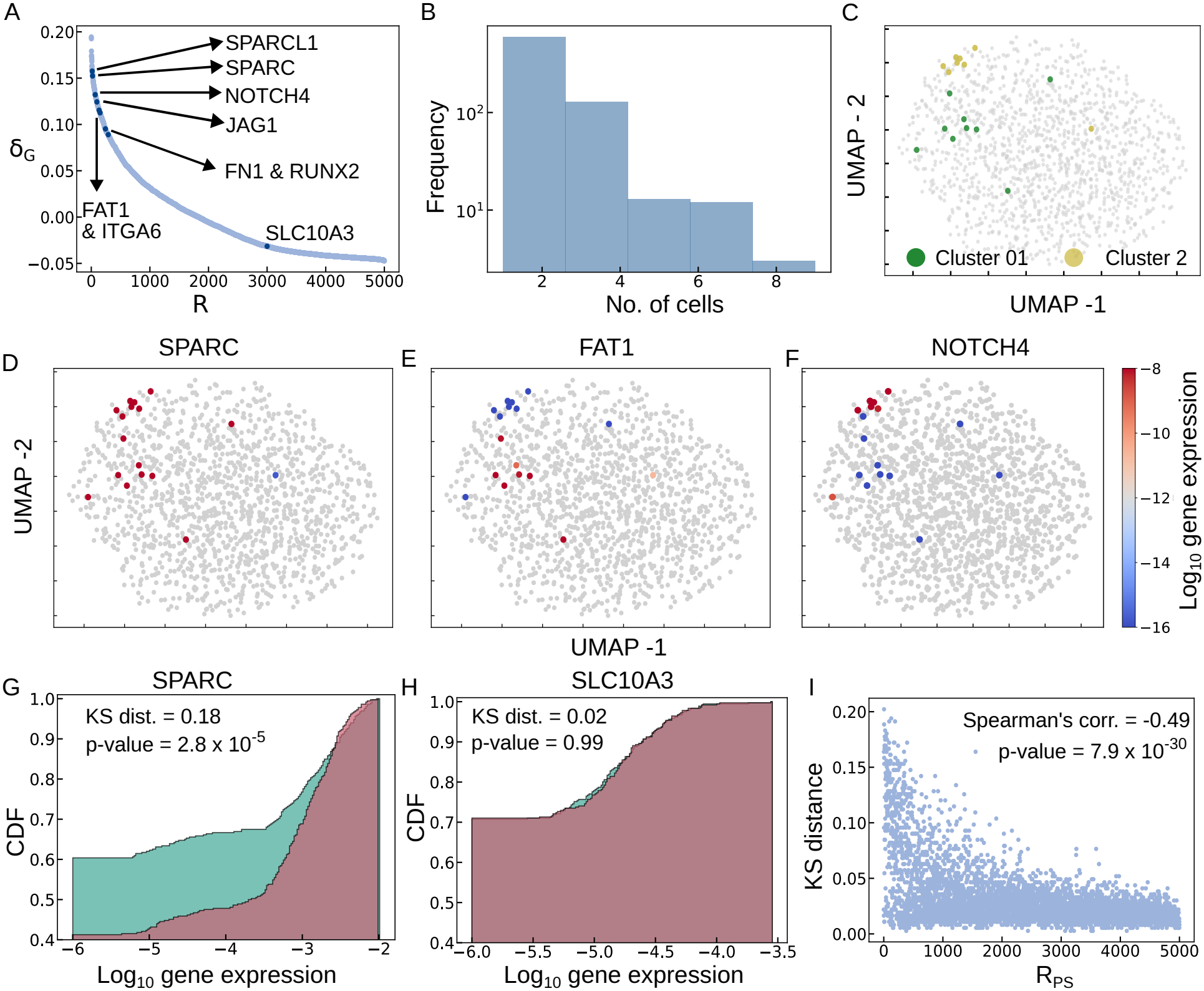
Lineages predicted by Power-TRACE in patient breast cancer tissue show coordinated expression states of genes related to drug tolerance. After preprocessing the scRNA-seq data, we use only epithelial and epithelial-derived cells for further analysis (following the **Methods** section, Ghosh et al., 2026^33^). Here, number of cells *n*_*c*_ = 1394, and number of genes *n*_*g*_ = 5000 (**Methods**). (A) A plot of Power-Seek metric *δ*_*g*_ vs Power-Seek rank of different genes. Higher *δ*_*g*_ denotes more memory. Different known breast cancer drug-resistance genes and extracellular matrix remodeling related genes are marked. An arbitrarily chosen non-memory gene (SLC10A3, Power-Seek rank R = 3000) is also marked. (B) Predicted cluster size distribution shows numerous small clusters. (C) UMAP embedding of the graph Laplacian eigenvector weights obtained during spectral clustering. Two example predicted clusters are in green and yellow. (D–F) The expression of memory genes in the two predicted clusters tends to be either all high or all low. (G–H) The CDF of the mean gene expression across predicted lineage clusters (green) and with cells shuffled across clusters (red). (I) We quantitatively show that top-ranked memory genes typically exhibit greater variation in mean gene expression across lineage clusters, by plotting the KS distance between the distributions of mean expression across predicted and shuffled clusters. We remove the singleton clusters from the analysis.

To explore the expression patterns of these tolerance-related genes on lineages, we next estimate the optimal number of clusters using the approach in Fig. 4F (see **SI Section 9**) and use Power-TRACE to discover numerous lineages in the dataset (Fig. 5B), with the optimal KS distance occurring at 705 clusters. We generate the UMAP embedding of the graph Laplacian eigenvector weights for the epithelial and epithelial-derived cells, and highlight two example predicted lineage clusters (Fig. 5C). Within a given predicted cluster, several of the genes like *SPARC, FAT1* and *NOTCH4* are either highly expressed or lowly expressed in most cells (Fig. 5D-F), reminiscent of results from cell lines.^4,5,36^ To check whether this pattern is specific to the top memory genes, we calculate for each gene its mean expression within each predicted lineage, after removing singletons (Fig. 5G-H, green histograms). As a control, we shuffle cells across the predicted lineages while keeping the cluster-size distribution the same, and recalculate the mean expression (Fig. 5G-H, red histograms). For a top memory gene such as *SPARC*, the KS distance between the two distributions is large (Fig. 5G). In contrast, for a non-memory gene such as *SLC10A3*, the KS distance is very small and the p-value is close to 1 (Fig. 5H). Across all genes, top-ranked memory genes tend to have higher KS distances (Fig. 5I). We find the same trend when we repeat this analysis on the WM989 melanoma dataset (see **SI Section 10**). Further, as a negative control, we use the breast cancer dataset with the lowest power-law exponent, which we expect to carry the least lineage information. In this dataset, the KS distance shows very little correlation with Power-Seek rank, as expected (Spearman’s corr. = -0.16, see **SI Section 10**). The relationship between KS distance and Power-Seek rank therefore serves as a quality check for lineage predictions. Together, these results provide evidence of coordinated expression signatures of drug-tolerance-associated genes in a patient tumor tissue.

## 3 Discussion

In this work, we extend our previous theoretical framework^33^ to show that the eigenvectors of the cell covariance matrix carry information on lineage relationships. In the earlier study, we developed an algorithm, Power-Seek, using only the eigenvalues of the cell covariance matrix to identify memory genes.^33^ Here, we show that the eigenvectors of the true cell covariance matrix have loadings that separate the branches of the lineage tree. We leverage this result via spectral clustering^48^ and develop Power-TRACE, an algorithm that recovers lineage relationships directly from a single snapshot scRNA-seq dataset. We demonstrate that although the true graph Laplacian (from spectral theory) and the true cell covariance matrix share the same eigenvectors, the sample graph Laplacian recovers lineage relationships better than the sample covariance matrix in our simulations. Benchmarking on multiple datasets with ground-truth barcodes, we demonstrate that alternate methods that cluster directly on gene expression perform poorly in comparison to Power-TRACE when the power law exponent is large. This suggests that Power-TRACE can to some extent distinguish gene expression similarity arising from similar cell-states of unrelated cells versus inheritance of expression levels along lineages.^16^ Interestingly, when applied to a patient breast cancer tissue dataset, Power-TRACE discovers coordinated expression (high or low) of known resistance markers like *FAT1* and *NOTCH4* and ECM-related genes like *SPARC* within predicted lineages. While there is growing recognition of coordinated expression of memory genes in the context of drug tolerance, these studies have been limited to cell lines due to the challenge of identifying lineages.^4,5,36^ Our work opens up the possibility of exploring such questions in patient tissue samples, and the results from the breast cancer tissue suggest that this phenomenon might be prevalent even in *in vivo* settings. In such practical situations where ground truth lineage information is not available, our work provides two important metrics to judge the reliability of reconstructed lineages: a large power-law exponent and a negative correlation between the KS distance and Power-Seek rank. Such retrospective quality control metrics are not available in existing algorithms that reconstruct lineages from scRNA-seq data.

An important aspect of Power-TRACE is that it recovers coarse lineage structure. This is expected from our theoretical results, since information on coarse clade-level relationships is contained in the top eigenvectors of the cell covariance or the bottom eigenvectors of the graph Laplacian matrices. These eigenvectors of the cell covariance correspond to the eigenvalues in the power-law regime and are therefore expected to carry lineage information. Finer lineage relationships, such as those between sisters, are contained in cell-covariance eigenvectors with small eigenvalues, whose structure will be affected by signals from gene interactions.^49^ This is in contrast to GEMLI, which uses iterative hierarchical clustering with a small default cluster size and tends to identify very small lineages of a few closely related cells.^34^ Consequently, GEMLI reaches its best ARI at a much larger number of clusters than the true number of barcoded lineages, while our method performs best close to the true number. The two approaches therefore recover different levels of the lineage tree, and an interesting future direction could be to combine these approaches in a principled manner to recover better resolved tree structures.

A natural question that arises from the use of RNA expression levels for reconstructing lineages, independent of the algorithm used, is the maximum lineage depth recoverable. This is limited by the timescales over which the expression of memory genes relaxes back to steady state. Cells that last shared a common ancestor many generations ago will no longer have correlated expression of memory genes, and their relationship cannot be recovered from the transcriptome alone. The memory timescales therefore set a fundamental limit on the lineage information contained in scRNA-seq data. On simulated data analyzed with Power-TRACE, this limitation is reflected in the decrease of the ARI with increasing cell division time, for a fixed distribution of relaxation timescales. Estimates of memory timescales in the literature are of the order of a few cell divisions. For instance, melanoma cells primed for drug tolerance were estimated to switch back to the drug-susceptible state once every 5–8 cell divisions on average.^37^ The coarse lineages we recover contain a maximum of ∼120 cells, which corresponds to six to seven generations, and is roughly consistent with the melanoma memory estimates.

There are a few cases where our algorithm does not perform well, for example in the MDA-MB-231D4 dataset. Interestingly, in such cases we find that the cell-cell correlations of ground-truth lineage-related cells (i.e., cells that share the same barcode) are difficult to distinguish from the correlations between random cell pairs. This would suggest the absence of any memory genes in these cells, explaining the poor performance of Power-TRACE. Another somewhat surprising aspect of these datasets is that they typically have a very large number of cells where a barcode appears only once. For instance, the MDA-MB-231D4 data has one very large cluster of ∼ 900 cells sharing a barcode, while 400 single cells have unique barcodes. Whether these patterns reflect real biology or are consequences of technical artifacts of the barcoding technology remains unclear at the moment.

Finally, we believe that our two complementary methods, Power-Seek^33^ and Power-TRACE, could be generalized to incorporate additional markers which are inherited across cellular generations. Given that our results on the eigenvalues and eigenvectors of the covariance matrix are completely general and do not depend on any specific property of scRNA-seq data, we envision that data types like DNA methylation and ATAC-seq could also be analyzed with Power-Seek and Power-TRACE. These epigenetic marks have been demonstrated to be heritable,^1,30,31,50,51^ and combining them with scRNA-seq in multi-modal single-cell datasets may enhance the accuracy of lineage reconstruction in the future.

## RESOURCE AVAILABILITY

### Materials availability

This study did not generate new materials.

### Data availability

The melanoma WM989 datasets used in this paper are available at GEO under accession code GSE237228 (two replicates). The breast cancer dataset MDA-MB-231 (before and after drug treatment) used in this paper is available in GEO under accession code GSE291678. The breast cancer dataset MDA-MB-231D4 used in this paper is available at GEO under accession code GSE233766. The breast cancer tissue data is available at GSE243280.^40^

## Acknowledgments

We acknowledge support from the Department of Atomic Energy, Government of India (under project RTI4006). SG and RA would like to thank Himanshu Singh for helpful discussions.

## Author contributions

Conceptualization, S.G., R.A., A.R., and S.C.; investigation, S.G., R.A.; methodology, S.G, R.A..; formal analysis, S.G, R.A..; visualization, S.G, R.A..; supervision, A.R. and S.C.; writing – original draft, S.G., A.R., and S.C.; writing – review & editing, S.G., A.R. and S.C.

## METHOD DETAILS

### Calculation of sample cell covariance

Given a matrix of gene expression values across cells, we center each gene expression around its mean over all cells and normalize it by the standard deviation across all cells. This is how we obtain the data matrix **X**_**S**_. The sample cell covariance matrix **C**_**S**_ is given by 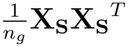.

### Calculation of power-law exponent

We calculate the power-law exponent by fitting a straight line to the set of eigenvalues in the power law regime of the *λ*-vs-Rank curve (plotted on a log-log scale). The number of points in the power law regime is calculated using the goodness-of-fit *R*^2^ value. The *R*^2^ value plotted as a function of the number of eigenvalues included in the fit generally has a few local maxima. We identify the threshold using the first maximum. The *R*^2^ values, as well as the number of eigenvalues used for calculating the power-law exponent are reported in **SI Section 1**. In the context of simulation data, we observe a single peak in the *R*^2^ as a function of the number of eigenvalues, and we choose that as the threshold to calculate the power-law exponent.

### Calculation of mean unique lineage barcodes from the ground truth data

For the memory genes: For each of the top 100 memory genes (as identified by the Power-Seek algorithm), we select a cluster of cells of a specific size in which that gene is highly expressed. Then we calculate the number of unique lineage barcodes (using ground truth data) in each cluster. This procedure is repeated for each of the top 100 memory genes. Thereafter, we calculate the mean and standard deviation of the number of lineage barcodes for a specific cluster size.

For non-memory genes: We select 100 genes with Power-Seek ranks between 4900 and 5000. All other procedures are the same as before.

For random cells: We randomly select a cluster of cells of a specified size and calculate the number of unique lineage barcodes in that cluster using ground truth lineage information. We repeat this process 100 times and thereafter calculate the mean and standard deviation of the unique number of lineage barcodes for a given cluster size.

### Analytical expression of number of unique lineage barcodes

Suppose we have *L* unique lineage barcodes with *n*_*i*_ cells carrying the *i*-th lineage barcode, and 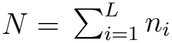 cells in total. For a given cluster of *k* cells, we define an indicator variable *x*_*i*_ that equals 1 if the *i*th barcode is present in the cluster and 0 if it is absent. If the cluster of cells is chosen randomly, the probability that *x*_*i*_ = 0 is given by 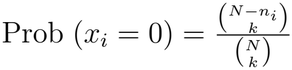 Now define 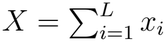, which gives the total number of unique barcodes in the cluster. The expected number of unique lineage barcodes in a randomly chosen cluster of size *k* is 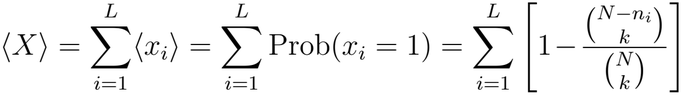.

### Model of gene expression dynamics

The model of gene expression dynamics is similar to our previously published work.^33^ We model the gene expression dynamics using an Ornstein-Uhlenbeck process,

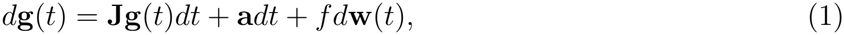

where **g** is a vector whose components are the gene expression levels (measured, for example, by mRNA concentration), **J** is the Jacobian matrix, *f* is the noise amplitude, and **w**(*t*) denotes the Wiener process. **a**, a vector with all elements equal to 1, determines the steady-state gene expression value.

The diagonal elements of the Jacobian matrix are −*μ* where *μ* is drawn from a Gamma distribution 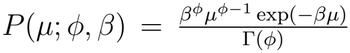, where Γ(*ϕ*) is the gamma function. A randomly chosen 1.5% of the off-diagonal elements of the Jacobian are drawn from a normal distribution.

### Cellular lineage simulation

We start with a single cell with *n*_*g*_ genes. Each daughter cell perfectly inherits the gene expression of the mother. The cell division time of each cell is drawn from a log-normal distribution 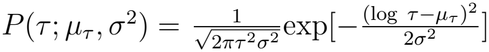 where *σ*^2^ = log(1 + *r*^2^) (*r* is coefficient of variation) and 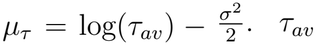 is average cell division time. If it is not mentioned otherwise, we use *r* = 0.1 for our simulations.

We solve Eq. (1) numerically using the Euler-Maruyama method. In our simulation, **a** is a column vector of dimension *n*_*g*_, with all elements equal to 1, *f* = 0.1. Diagonal elements of **J** are drawn from a Gamma distribution *P* (*μ*; *ϕ* = 2, *β* = 2). A randomly chosen 1.5% of the off-diagonal elements of the Jacobian are drawn from a normal distribution with mean 0 and standard deviation 0.05. To ensure the stability of dynamics, we require all of the eigenvalues of **J** to have negative real parts.

The initial state of all genes is uniformly randomly sampled in the interval (0, 1). We first let the gene expression dynamics in a single cell reach steady state by running it without cell division for *t* = 1000. We stop the cell division process when the number of cells reaches a prescribed maximum *n*_*c*_, giving us a gene expression matrix of dimension (*n*_*c*_, *n*_*g*_).

For plots in Fig. 2, if it is not otherwise stated, we use *n*_*c*_ = 512 and *n*_*g*_ = 1024. For any two cells, if the distance to their common ancestor is greater than 4 divisions, we consider them not to be in the same lineage cluster.

### Calculating sample graph Laplacian matrix

After calculating **C**_**S**_, we apply the Power-Seek algorithm, as detailed in previous work. After obtaining the Power-Seek ranks, we select the 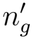 top-ranked genes and construct a reduced gene expression data matrix 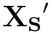 with *n*_*c*_ cells and 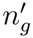 genes. We calculate the corresponding reduced sample cell covariance matrix 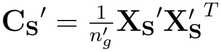 .

For clustering, we define the distance matrix **R** as 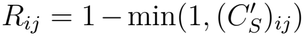. We calculate the affinity matrix 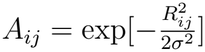, where *σ* is chosen as the median of all the elements in the distance matrix. We calculate a degree matrix **D** which is a diagonal matrix with elements *D*_*ii*_ = Σ _*j*_ *A*_*ij*_. Finally, we calculate the graph Laplacian **L** = **I** − **D**^*−*1*/*2^**AD**^*−*1*/*2^, where **I** is an identity matrix of dimension (*n*_*c*_, *n*_*c*_).

### Clustering using covariance matrix

We calculate the eigenspectrum of the sample cell covariance matrix **C**_**S**_ and perform k-means clustering using the normalized eigenvectors corresponding to the *m* largest eigenvalues of **C**_**S**_. For Fig. 2G, we consider *m* = 100.

### Clustering using graph Laplacian matrix

We calculate the eigenspectrum of the graph Laplacian matrix **L** and perform k-means clustering using the normalized eigenvectors corresponding to the *m* smallest eigenvalues of **L**, excluding the smallest eigenvalue, 0. For Fig. 2G, we consider *m* = 100.

### Power-TRACE algorithm

Here we summarize the steps of the Power-TRACE algorithm.

- From a data matrix **X**_*S*_, obtained after preprocessing (details for scRNA-seq data are given below) of shape (*n*_*c*_, *n*_*g*_), we calculate the cell covariance matrix 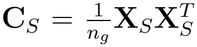. Thereafter, we plot the eigenvalues of **C**_*S*_ vs rank in a log-log plot to identify power law structure. The algorithm should only be applied if the power-law exponent is above a certain threshold. Empirically, we find that an exponent of ≈0.6 suffices and ≈0.3 is too low.
- Optionally apply the Power-Seek algorithm. Details of the Power-Seek algorithm can be found in our previously published work.
- If applying Power-Seek, select 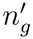 top ranked memory genes (we choose 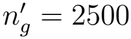) and form a reduced data matrix 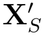 of shape 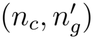. Thereafter, we calculate the reduced cell covariance matrix 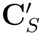 of shape (*n*_*c*_, *n*_*c*_).
- Perform Spectral Clustering. Calculate the graph Laplacian matrix as prescribed above (in the ‘Calculating sample graph Laplacian matrix’ section).
- Select normalized eigenvectors corresponding to the *m* smallest eigenvalues of the graph Laplacian matrix, excluding the smallest eigenvalue 0. *m* is chosen equal to the number of clusters required, and can be optimized by maximizing the KS distance between the distribution of pairwise cell-correlations within clusters and within randomly chosen cells. Apply a *k*-means clustering algorithm in the subspace defined by the selected eigenvectors of the graph Laplacian matrix.

### scRNA-seq data processing

We have used scRNA-seq data and lineage barcodes from multiple publicly available sources. A detailed list of these can be found in the ‘Data availability’ section. Here, we summarize our preprocessing steps, which are identical to those used in our previous work.33

We preprocess the raw count data using Seurat v5.52 First, we filter cells based on the number of unique genes in each cell and a high percentage of unique mitochondrial gene counts. We also remove genes that are not expressed in any cell. We normalize the UMI count for each gene in each cell by the total raw UMI count in that cell. This helps reduce the variability due to sequencing depth in scRNA-seq experiments.

We previously found that sparsity affects the eigenspectrum of the cell covariance matrix.33 Therefore, we remove genes that are expressed in fewer than a specific number of cells.

As we found previously, certain outliers can show up as memory genes.33 We remove those genes using the procedure detailed in previous work. Then, we select 5000 genes with the highest coefficient of variation across cells, giving an experimental count matrix of dimension (*n*_*c*_, 5000).

Then, we center the expression of each gene at its mean, normalize it by the standard deviation across all cells, and obtain a data matrix **X**_*S*_. We define the cell covariance matrix as 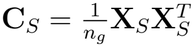 .

### Implementation and parameter settings of existing methods

**GEMLI**: Here, we follow the preprocessing steps defined by Eisele et al.34 The raw data matrix was filtered and normalized by scaling the total counts per cell to the median library size across cells and used as input to GEMLI. Lineage prediction was performed using GEMLI’s `predict_lineages_multiple_sizes` function, with 10 iterations (default setting) of random marker-gene sampling and maximum cluster-size thresholds ranging from 2 to 50 cells. The resulting output was multiple lineage predictions with different cluster numbers. For our work, we choose either the best ARI or the ARI closest to the ground-truth cluster numbers.

### Hierarchical clustering

We apply this method on the WM989 melanoma dataset (replicate 1) to generate Fig. 3D. From the cell-by-gene count matrix of dimension (7590, 5000), we choose the top 2500 genes by Power-Seek rank. The expression of each gene is centered at its mean and scaled by its standard deviation across all cells, yielding the data matrix **X**_**S**_. Thereafter, we calculate the cell covariance matrix **C**_**S**_ of dimensions (7590, 7590), and the distance matrix **R** as *R*_*ij*_ = 1 − min(1, (*C*_*S*_)_*ij*_). We then perform hierarchical clustering using Ward’s linkage method. The resulting dendrogram is cut at different levels to obtain cluster assignments across a range of cluster numbers. For Fig. 3D, we choose the best ARI (0.160, number of clusters = 310) .

#### PCA and K-means

We calculate **X**_**S**_ as prescribed in the previous paragraph. Then, we perform Principal Component Analysis (PCA) on **X**_**S**_. We retain the first 10 principal components. Even though these components explain only 9.62% of the total variance, increasing the number of PC components up to 1000 (explaining 72.6% of the variation) does not change our results. We perform the K-means clustering (scikit-learn v1.5.1, 50 initializations, maximum 500 iterations) on the 10-dimensional PCA space for K = 50 to 200 in increments of 5. Then, we use the best ARI (0.058, number of clusters = 86) for Fig. 3D.

#### Seurat

First, we log transform the cell-by-gene data matrix **X**_**S**_ of dimensions (7590, 5000). Then, we use a Seurat function `ScaleData()` and perform a Principal Component Analysis. The first 50 principal components are used for the downstream analysis. Using the `FindNeighbors()` function, we construct a k-nearest-neighbor graph (k = 20, default setting). Using the `FindClusters()` function, we predict clusters using the Louvain algorithm (default setting) across resolution parameters from 3.0 to 35.0 in increments of 0.2. For Fig. 3D, we use the prediction with the best ARI (0.191, number of clusters = 212 clusters).

