## Supplemental Information for "Heritable memory genes allow reconstructing cell-division lineages from a single snapshot scRNA-seq dataset"

*Emails for correspondence: shaon@ncbs.res.in and archishman@ncbs.res.in*

December 5, 2026

[*]These authors contributed equally to this work.

[†]These authors contributed equally to this work.

### Contents

**S1 Calculation of power-law exponents** **2**

**S2 Ground truth lineage distribution** **2**

**S3 KS distance between expression distributions using ground truth** **2**

**S4 Analytical expression for the Eigenspectrum of the true covariance matrix** **3**

**S5 Analytical expression of eigenvectors of true graph Laplacian matrix** **5**

**S6 KS distance between cell-cell correlation distributions across lineage-related cells and random cells** **6**

**S7 Cell cycle genes do not affect the predicted ARI** **6**

**S8 Spectral clustering does not achieve perfect lineage recovery in numerical simulations** **7**

**S9 Processing of breast cancer tissue data** **8**

**S10 Comparison of KS distance vs Power-Seek rank** **9**

### S1 Calculation of power-law exponents

| Dataset | Threshold (No. of eigenvalues) | $R^2$ value | Power-law exponent |
| --- | --- | --- | --- |
| Melanoma (WM989-Replicate 1) | 48 | 0.92 | 0.661 |
| Melanoma (WM989-Replicate 2) | 40 | 0.91 | 0.666 |
| MDA-MB-231 (Pretreatment) | 140 | 0.92 | 0.375 |
| MDA-MB-231 (Drug treated) | 148 | 0.88 | 0.346 |
| MDA-MB-231D4 | 138 | 0.99 | 0.340 |
| Breast cancer tissue data | 40 | 0.87 | 0.47 |

**Table 1:** We report the threshold of the number of eigenvalues to fit a straight line in the $\log\lambda$-vs-log(R) curve, the goodness of fit ($R^2$-value) and the power-law exponent for all the scRNA-seq datasets used in this work.

### S2 Ground truth lineage distribution

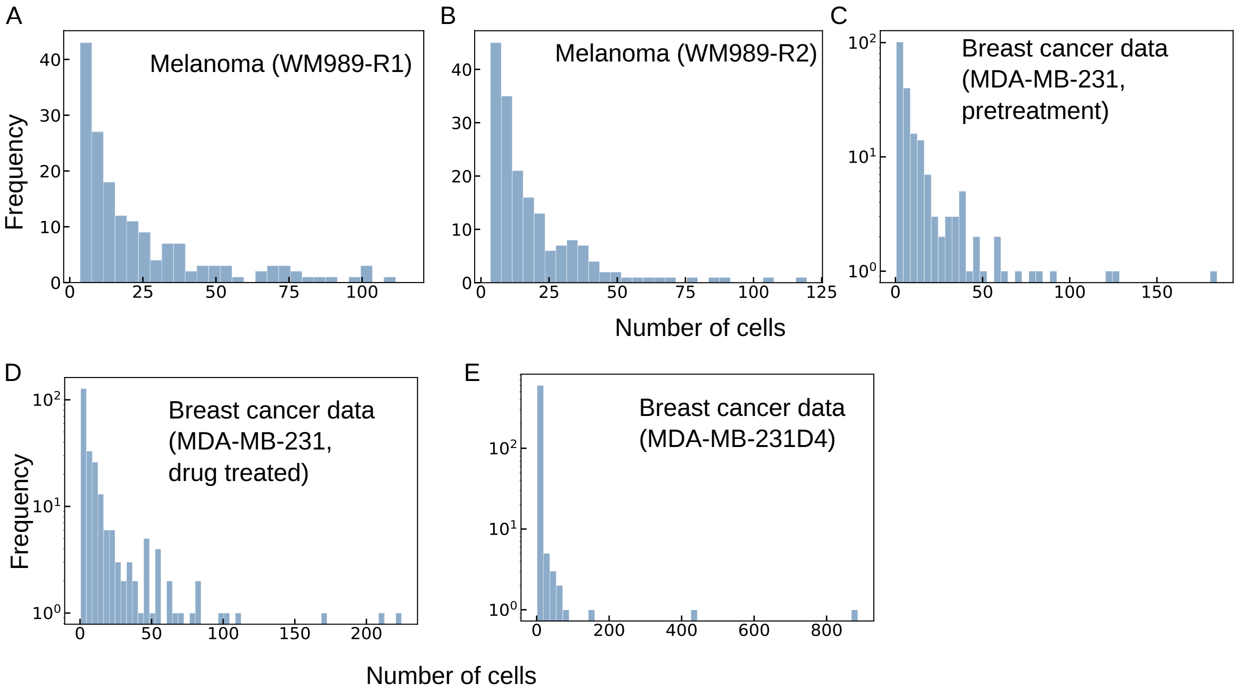

**Figure S1: Lineage size distribution from the ground truth data using the barcodes.**

### S3 KS distance between expression distributions using ground truth

For each dataset, we define a pool of cells using the 5 largest clusters defined by ground truth barcodes. Thereafter, for each gene, we calculate the KS distance between the gene expression distribution across all cells and that of the specific pool. Across all datasets, we find that higher-ranked memory genes tend to have higher KS distances. We also calculate Spearman's correlation between the KS distance and rank to statistically understand the strength of this monotonic relationship. We observe that in one breast cancer cell line (MDA-MB-231D4), the correlation strength is very low. This observation agrees with our previous finding that a lower power-law exponent indicates a weak lineage relationship (Fig. 1C and 1F).

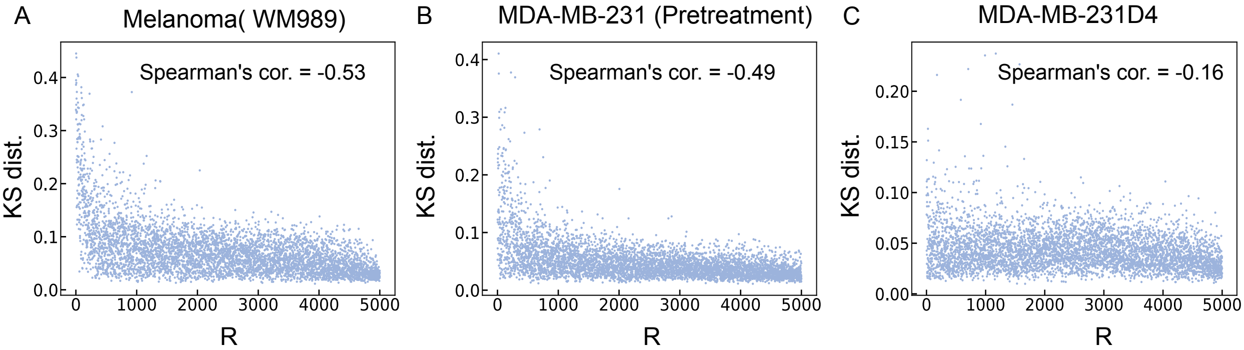

**Figure S2: Correlation of KS distance with Power-Seek rank.** KS distance between gene expression distribution across all cells and a pool of cells formed by the 5 largest clusters using ground truth lineage barcodes.

Since many low-ranked memory genes have KS distance very close to 0, we want to check for monotonicity among the top memory genes. For the top 500 memory genes, the melanoma dataset and the MDA-MB-231 (Pretreatment) dataset have Spearman's correlation of -0.58 and -0.32, respectively.

### S4 Analytical expression for the Eigenspectrum of the true covariance matrix

In our previous work,[1] we derived the analytical expression of the true cell-cell covariance matrix in detail. Here, we provide a brief derivation for completeness.

#### S4.1 Structure of true cell covariance matrix

We model gene expression dynamics using an Ornstein-Uhlenbeck process,

$$d\mathbf{g}(t) = \mathbf{J}\mathbf{g}(t)dt + \mathbf{a}dt + fd\mathbf{w}(t), \tag{S1}$$

where $\mathbf{g}$ is a vector whose components are the gene expression levels (measured, for example, by mRNA concentration), $\mathbf{J}$ is the Jacobian matrix, $f$ is the noise amplitude, and $\mathbf{w}(t)$ denotes the Wiener process, and $\mathbf{a}$ is a constant vector controlling the steady-state gene expression state.

The true cell covariance matrix is the ensemble-averaged cell covariance matrix. The covariance $\boldsymbol{H}(t-t')$ of gene expression $\boldsymbol{g}$ at two different time points ($t$ and $t'$, where $\Delta t = t - t' < 0$) is defined as:

$$\boldsymbol{H}(\Delta t) = \langle [\boldsymbol{g}(t) - \langle \boldsymbol{g}(t) \rangle][\boldsymbol{g}(t') - \langle \boldsymbol{g}(t') \rangle]^T \rangle \tag{S2}$$

For simplicity, we assume here that the cell division time $\tau_c$ is fixed and the daughter cells inherit the parent's gene expression perfectly. The Jacobian $\mathbf{J}$ is diagonal. The diagonal elements $(-\mu_i)$ of $\mathbf{J}$ are the negative of the characteristic relaxation rates of genes $(\mu_i)$. If the distance of the common ancestor of two cells is $m$ divisions, the covariance between those two cells is then given by $\sum_{i=1}^{n_g} \exp(-2\mu_i m \tau_c)$. If there are $b$ divisions in total, the final branch will have $2^b$ cells. The true cell covariance matrix for our model is

$$\boldsymbol{C}^{\text{true}} = \frac{1}{n_g} \begin{bmatrix} n_g & \sum_{i=1}^{n_g} \exp(-2\mu_i\tau_c) & \cdots\cdots & \sum_{i=1}^{n_g} \exp(-2b\mu_i\tau_c) \\ \sum_{i=1}^{n_g} \exp(-2\mu_i\tau_c) & n_g & \cdots\cdots & \sum_{i=1}^{n_g} \exp(-2b\mu_i\tau_c) \\ \vdots & \vdots & & \\ \sum_{i=1}^{n_g} \exp(-2b\mu_i\tau_c) & \sum_{i=1}^{n_g} \exp(-2b\mu_i\tau_c) & \cdots\cdots & n_g \end{bmatrix} \tag{S3}$$

#### S4.2 Analytical expression of eigenvalues of true covariance matrix

The lineage relationship creates a block structure in the true covariance matrix. This leads to the eigenvalues of the true cell covariance matrix being degenerate. For $b$ divisions, there are a total of $(b+1)$ unique eigenvalues. The analytical eigenspectra of the true cell covariance matrix (from

Eq. S3) is:

$$
\lambda_i^{\mathrm{u}} = \begin{cases} 1 + \sum_{j=1}^{b} 2^{j-1}\alpha_j & \text{when } i = 0, \\ 1 + \sum_{j=1}^{b-i} 2^{j-1}\alpha_j - 2^{b-i}\alpha_{b-i+1} & \text{when } 0 < i < b, \\ 1 - \alpha_1 & \text{when } i = b, \end{cases} \tag{S4}
$$

where $\alpha_j = \frac{1}{n_g}\sum_{i=1}^{n_g} \exp\Big[-2j\mu_i\tau_c\Big]$ and $\lambda_i^{\mathrm{u}}$ are the sorted unique eigenvalues. The degeneracies of the eigenvalues are $2^{i-1}$ except at $i = 0, 1$ which have one eigenvalue each.

#### S4.3 Analytical expression of eigenvectors of true covariance matrix

The eigenvector corresponding to the principal eigenvalue ($i = 0$) is, $\mathbf{v}_{i=0} = \frac{1}{2^{b/2}} \begin{pmatrix} 1 & 1 & \cdots & 1 \end{pmatrix}^T$.

For each $i$, there is a unique eigenvalue $\lambda_i^u$ and $2^{i-1}$ eigenvectors. The analytical expression for the eigenvector corresponding to eigenvalue $\lambda_i^u$ (where $u$ ranges from 0 to $2^{i-1} - 1$) is :

$$
\mathbf{v}_i^u(m) = \begin{cases} \frac{1}{\sqrt{2^{b-i+1}}} & u2^{b-i+1} \leq m < u2^{b-i+1} + 2^{b-i} \\ -\frac{1}{\sqrt{2^{b-i+1}}} & u2^{b-i+1} + 2^{b-i} \leq m < (u+1)2^{b-i+1} \\ 0 & \text{otherwise,} \end{cases} \tag{S5}
$$

where $m$ denotes $m^{th}$ element of a $2^b$ dimensional vector. Any rotation of these eigenvectors within the subspace constitutes an equally valid basis.

Interestingly, we note that the eigenvectors do not depend on the elements of the true cell covariance matrix but only on its block structure.

### S5 Analytical expression of eigenvectors of true graph Laplacian matrix

From the true cell covariance matrix $\mathbf{C}^{\text{true}}$, we can calculate the distance matrix $\mathbf{R}$ as $\mathbf{R}_{ij} = 1 - \mathbf{C}_{ij}^{true}$. Using this, we calculate the affinity matrix $\mathbf{A}_{ij} = \exp[-\frac{R_{ij}^2}{2\sigma^2}]$, where $\sigma$ is chosen as the median of all the elements in the distance matrix. Therefore, $\mathbf{A}$ also has a block structure. The degree matrix is defined as $\mathbf{D}_{ii} = \sum_j \mathbf{A}_{ij} = c$, where $c$ is a constant. We use the following definition of the graph

Laplacian matrix, $\mathbf{L} = \mathbf{I} - \mathbf{D}^{-\frac{1}{2}}\mathbf{A}\mathbf{D}^{-\frac{1}{2}} = \mathbf{I} - \frac{1}{c}\mathbf{A}$. Therefore, we can show easily that $\mathbf{L}$ also has a similar block structure due to lineage dynamics. In the context of the true cell covariance matrix, we have previously shown that eigenvectors only depend on a block-like structure. Therefore, the eigenvectors of the true graph Laplacian matrix have the same analytical expression.

### S6 KS distance between cell-cell correlation distributions across lineage-related cells and random cells

Here, for each dataset, we use 5000 highly variable genes to calculate cell-cell correlations. We calculate the KS distance between the distribution of cell-cell correlation across lineage related cells and across randomly sampled cells. Similar plots for two other datasets, melanoma (WM989-replicate 1) and breast cancer cell line (MDA-MB-231D4), are shown in the main text (Fig. 3B and Fig. 4C, respectively).

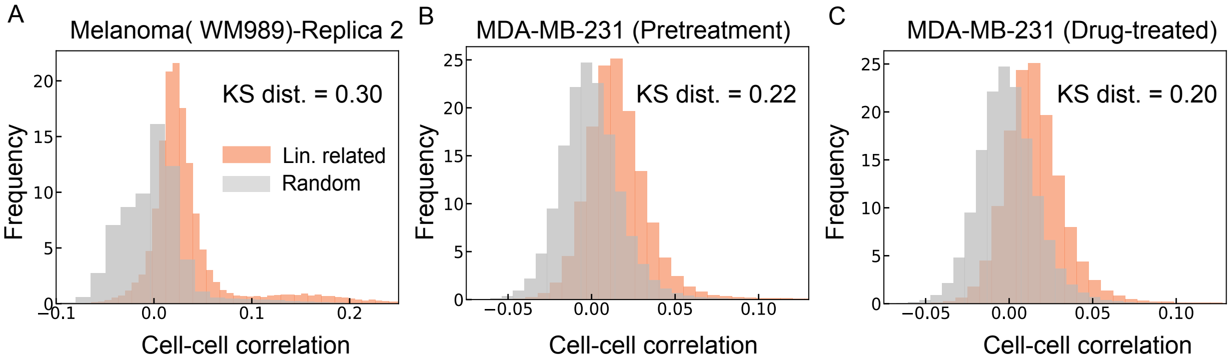

**Figure S3: Difference in cell-cell correlations in lineage-related and randomly sampled cells.** KS distance between cell-cell correlation distributions across all lineage-related cells using ground truth lineage barcodes and a pool of randomly sampled cells.

### S7 Cell cycle genes do not affect the predicted ARI

To examine the effect of cell-cycle genes on lineage cluster prediction, we first remove these genes (defined using the Seurat v5 list[2]) from the top 5000 most variable genes in the WM989 melanoma dataset (replicate 1). Thereafter, we use Power-TRACE on filtered count matrix across a range of cluster numbers. Comparing Fig. **S**4 with Fig. 3E in the **main text** shows that removing cell-cycle genes has minimal effect on lineage cluster prediction.

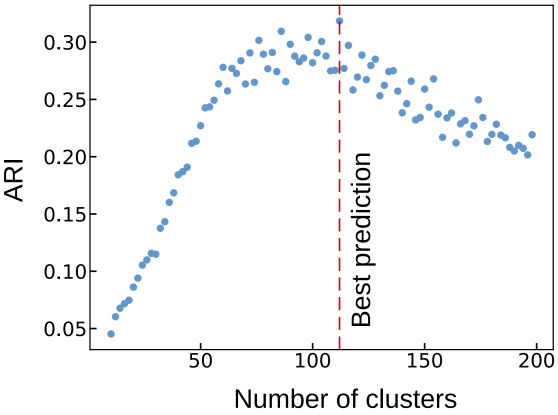

**Figure S4: Effect of removing cell cycle genes.** Optimal ARI is 0.32 at K = 112. Both are comparable to Fig. 3E. This comparison shows cell cycle genes have minimal effect on lineage cluster prediction.

### S8 Spectral clustering does not achieve perfect lineage recovery in numerical simulations

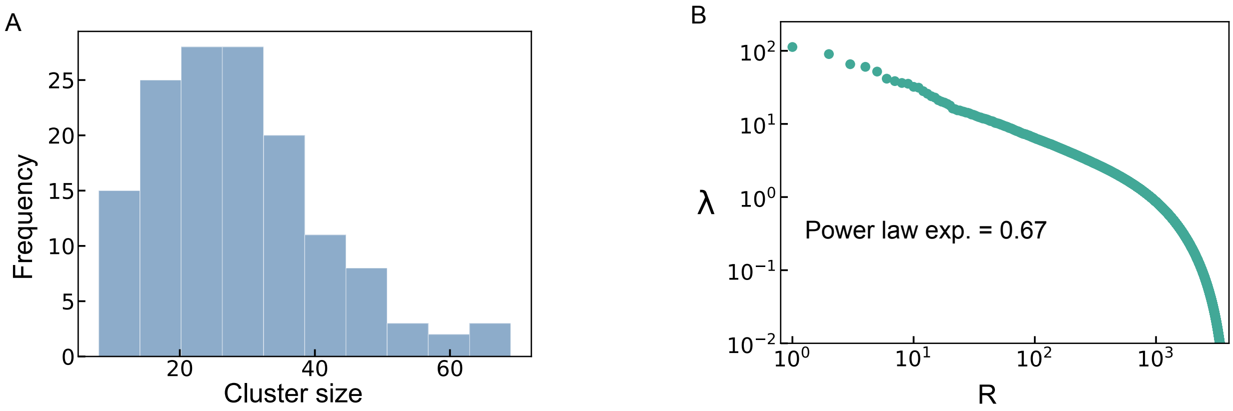

**Figure S5: Spectral clustering does not achieve perfect lineage recovery in numerical simulations.** In the simulation, number of cells $n_c = 4096$ and number of genes $n_g = 4096$. We use the average cell division time $\tau_{av} = 0.2$ and coefficient of variation $r = 0.5$ for the simulation. We choose these parameters to match the power law exponent and average lineage cluster size observed in WM989 melanoma data. (A) For any cell pair, if the distance to the common ancestor is less than 6 divisions, they are assigned to the same lineage cluster. Because of heterogeneity in cell division times, we observe heterogeneity in cluster sizes. (B) Eigenvalues of cell covariance as a function of their rank. Power law exponent is close to what we observe in the WM989 melanoma dataset.

We conduct a numerical simulation to test the upper limit of lineage prediction accuracy achievable with spectral clustering in the presence of Gaussian noise only in gene expression dynamics. The model of gene expression dynamics and cellular lineage simulation follows the same procedure as described in the **Methods** section in the main text. We define that for any cell pair, if the distance to the common ancestor is less than 6 divisions, they are assigned to the same lineage cluster.

We aim to match the power-law exponent and lineage distribution observed in the WM989 melanoma dataset (replicate 1). The number of cells (with experimental lineage barcodes) is 4219, and the average cluster size is around 24.9. In our numerical simulation, we have 4096 genes and 4096 cells. Across 10 realizations, the mean of the average cluster size is 28.9, with a standard deviation of approximately 12 within each realization. Fig. **S**5A shows a cluster size distribution for a single realization. The mean power law exponent is $0.67 \pm 0.02$, and the mean ARI is $0.68 \pm 0.001$. Fig. **S**5B shows the eigenspectrum of the cell covariance matrix for that realization.

### S9 Processing of breast cancer tissue data

Tissue data may include multiple cell types; their associated components in cell-cell correlations might confound decoding of the lineage clusters. Therefore, after preprocessing the scRNA-seq data (**Methods**), we identify clusters of 1394 epithelial and epithelial-derived cells (Fig. **S**6A) (following the **Methods** section of Ghosh et al., 2026[1]). Thereafter, from a cell-by-gene count matrix of size (1394, 5000), we compute the eigenspectrum of the cell covariance matrix. In the preprocessing step, we remove all canonical cell cycle genes according to the list given in Seurat[2] (before selecting top 5000 highly variable genes according to the coefficient of variation across cells). The cell covariance eigenspectrum shows a power law signature with exponent 0.47 (Fig. **S**6B). In Fig. **S**6C, we plot the KS distance as a function of the number of clusters as in Fig. 4F in the main text.

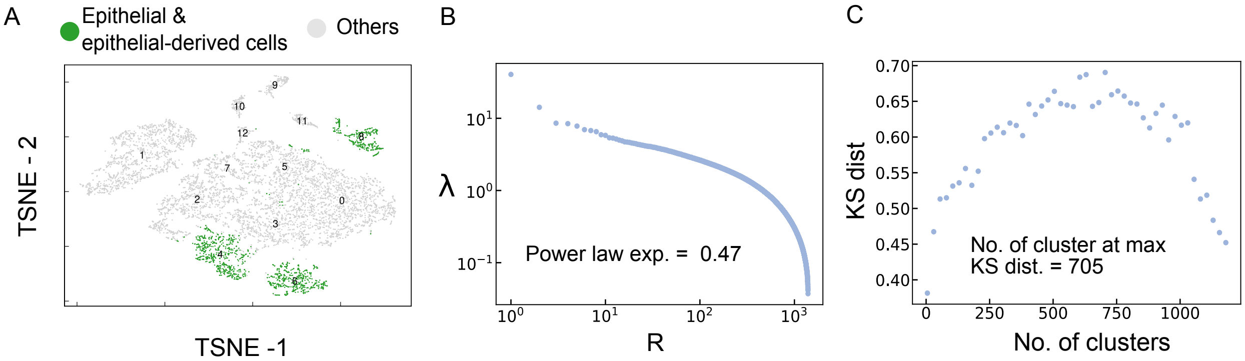

**Figure S6: Processing of the breast cancer tissue dataset.** (A) Breast cancer tissue data shows multiple cell types. For downstream analysis, we use only epithelial and epithelial-derived cells. (B) We obtain a cell-by-gene count matrix with dimension (1394, 5000). The eigenspectrum of the cell covariance matrix shows a power-law signature. (C) We obtain the maximum KS distance between the distribution of cell-cell correlations for (predicted) lineage-related cells and that for randomly chosen cells when the number of clusters is 705. We use this as an input to Power-TRACE.

### S10 Comparison of KS distance vs Power-Seek rank

We plot KS distance vs Power-Seek rank ($R_{PS}$) following the method described in Fig. 5I in the main text for the WM989 melanoma dataset (Replicate 1) (Fig. **S**7A) and the breast cancer dataset with the lowest power-law exponent, MDA-MB-231D4 (Fig. **S**7B).

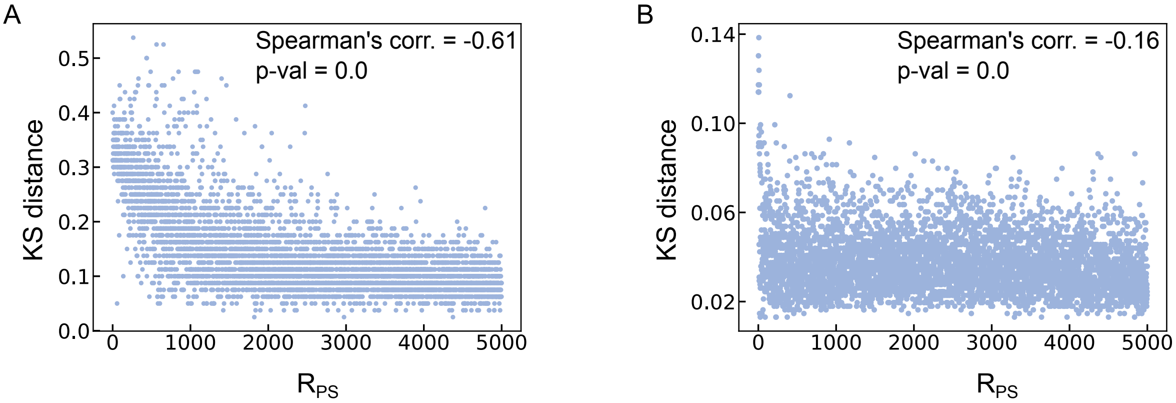

**Figure S7: Comparison of KS distance vs. Power-Seek rank following the method described in Fig. 5I (main text).** (A) WM989 melanoma dataset (replicate 1). Top memory genes typically show higher KS distance. (B) MDA-MB-231D4 breast cancer cell line. The correlation between Power-Seek rank and KS distance is very low.
